# In vivo base editing rescues visual function in a Wolfram syndrome mouse model

**DOI:** 10.64898/2026.12.24.776675

**Authors:** Steven Bergmans, Fatemeh Arefeh Nami, Manuel Ángel Gutiérrez de Ravé Hidalgo, Astrid De Vriese, Tine Van Bergen, Mattijs Bulcaen, Iene Kemps, Lien Cools, Marianne Carlon, Catherine Verfaillie, Lieve Moons, Lies De Groef

**Affiliations:** KU Leuven, Leuven Brain Institute, Department of Biology, Animal Physiology and Neurobiology Division, Cellular Communication and Neurodegeneration, 3000 Leuven, Belgium; KU Leuven, Leuven Brain Institute, Department of Biology, Animal Physiology and Neurobiology Division, Neural Circuit Development & Regeneration, 3000 Leuven, Belgium; KU Leuven, Department of Development and Regeneration, Stem Cell Institute, 3000 Leuven, Belgium; KU Leuven, Department of Pharmaceutical and Pharmacological Sciences, Molecular Virology and Gene Therapy, 3000 Leuven, Belgium; Merkin Institute of Transformative Technologies in Healthcare, Broad Institute of MIT and Harvard, Department of Chemistry and Chemical Biology, Harvard University, and Howard Hughes Medical Institute, Cambridge, MA, USA

**Keywords:** Wolfram syndrome, genome editing, adenine base editor, neuroprotection, retina

## Abstract

Wolfram syndrome is a rare, progressive disorder caused by biallelic *WFS1* variants, in which optic atrophy is among the earliest and most disabling manifestations and no therapy addresses the underlying genetic defect. Base editing can correct the causal allele while preserving its native regulation, unlike gene augmentation. Here we demonstrate that in vivo adenine base editing preserves visual function in a Wolfram syndrome mouse model. We built a dual-AAV split-intein ABE9 system that circumvents the cargo limit of a single vector, and validated the editor in primary retinal cultures, where it lowered mutant allele load. As a testbed we generated a knock-in mouse carrying the partially humanized nonsense variant *Wfs1* p.Q670X; these mice lose visual acuity, contrast sensitivity and retinal ganglion cell function from four months while ganglion cell density is preserved to nine months, defining a pre-degenerative therapeutic window. A single intravitreal injection at two months restored WFS1 expression and returned visual acuity and retinal ganglion cell function to wild-type levels for at least 5.5 months. Substantial benefit was obtained with 71% of retinal ganglion cells co-transduced, suggesting complete correction is not required. These results establish mutation-specific base editing as a disease-modifying strategy for inherited optic neuropathies.

## Introduction

Wolfram syndrome is a rare, progressive genetic disorder characterized by juvenile-onset diabetes insipidus, diabetes mellitus, optic nerve atrophy, sensorineural hearing loss and broader neurological degeneration. The classical form, also known as DIDMOAD syndrome, is generally caused by biallelic pathogenic variants in *WFS1*, which encodes wolframin, with exon 8 being a mutational hotspot. Loss of functional wolframin results in chronic endoplasmic reticulum (ER) stress, impaired mitochondrial function and increased susceptibility to apoptosis, particularly in metabolically active and long-lived cell populations such as pancreatic β cells and neurons [1–4]. Although current clinical management can alleviate the diabetic manifestations, no treatment presently prevents the progressive loss of affected cells.

Optic atrophy is one of the defining and most debilitating manifestations of Wolfram syndrome. Generally developing during childhood, it is associated with progressive loss of visual acuity, impaired color vision and central visual field defects [2, 5]. The underlying optic neuropathy is predominantly characterized by degeneration of retinal ganglion cells and their axons, which form the optic nerve. Optical coherence tomography studies have demonstrated progressive thinning of the retinal nerve fiber layer and ganglion cell layer in affected individuals [5, 6]. Because mature retinal ganglion cells have no capacity for regeneration, a treatment intended to preserve vision would probably need to be administered before extensive neuronal and axonal loss has occurred.

Base editing represents a promising strategy for addressing the genetic cause of Wolfram syndrome. Base editors combine a catalytically impaired CRISPR-associated protein with a nucleotide deaminase, enabling selected nucleotide substitutions without creating a conventional DNA double-strand break [7]. Cytosine base editors predominantly mediate C•G-to-T•A conversions, whereas adenine base editors mediate A•T-to-G•C conversions. For compatible pathogenic variants, base editing could restore the endogenous *WFS1* sequence while retaining the native regulatory context of the gene. This differs from gene augmentation strategies, which introduce an additional functional gene copy rather than correcting the disease-causing allele. Nevertheless, the feasibility of base editing depends on the specific *WFS1* variant, the availability of a suitable protospacer-adjacent motif near the *WFS1* variant, the positioning of the pathogenic nucleotide within the base editor’s activity window and the absence of unacceptable bystander or off-target edits [7]. The retina is a clinically relevant target tissue for evaluating this therapeutic approach. It can be treated by local, intravitreal injection, potentially reducing systemic exposure and the dose needed, and treatment effect can be relatively easily monitored using non-invasive techniques such as electrophysiology, retinal imaging and visual function testing.

Consequently, Wolfram-associated optic neuropathy represents both an unmet medical need and a measurable model for evaluating mutation-specific gene correction. In this study, we characterize the ocular phenotype of a novel knock-in Wolfram syndrome mouse model, and evaluate base editing as a potential disease-modifying therapy. We demonstrate that base editing can correct the pathogenic *WFS1* variant, restore wolframin protein levels, reduce cellular stress and preserve retinal ganglion cells in this Wolfram syndrome mouse.

## Materials and Methods

### Experimental animals

To create the *Wfs1* p.Q670X mouse line, a guide RNA targeting the mouse *Wfs1* locus, a donor oligo carrying the p.Q670X nonsense mutation (CAA to TAG) and two silent mutations partly humanizing the *Wfs1* gene (p.N663=, AAC to AAT, and p.L666=, CTC to CTG), and Cas9 were co-injected into fertilized C57BL/6J mouse oocytes to generate targeted knock-in offspring. F0 founder animals were identified by PCR followed by sequence analysis and subsequently bred with wildtype C57BL/6J mice to assess germline transmission and generate F1 animals.

Genotyping and sequencing were performed using 5′ TCTCAGTGATGGGGATGGTCAAG 3′ (forward primer) and 5′ TAGCGGTCAAACTTCTTGATGTG 3′ (reverse primer), yielding a 466 bp amplicon. The PCR amplification was performed in a thermal cycler (Biometra) with an initial denaturation at 94 °C for 3 min, followed by 33 cycles of denaturation at 94 °C for 30 s, annealing at 60 °C for 30 s, and extension at 72 °C for 50 s. The reaction was completed with a final extension at 72 °C for 4 min. As the silent p.N663= mutation introduced a unique TasI restriction site, the PCR product was next subjected to a restriction digestion (AATT, Thermo Scientific) for 1 hour at 65 °C, allowing genotype discrimination by restriction fragment length. Digested PCR products were separated by electrophoresis on a 1.5% agarose gel.

Mice were bred and housed under standard laboratory conditions with ad libitum access to food and water. Heterozygous mice were used for breeding, whereas only wild type (Wt/Wt) and homozygous mutant (Tg/Tg) littermates were included in experiments. Functional assessments were performed in both male and female mice, while base editing experiments were performed exclusively in female mice. All recordings, measurements, and analyses were performed blinded to genotype and/or treatment group. Mice presenting with cataracts or opaque corneas were excluded from the study.

### Survival curve

Survival was monitored in a cohort of 137 mice, consisting of 48 Tg/Tg males, 29 Wt/Wt males, 32 Tg/Tg females and 28 Wt/Wt females. The date of spontaneous death or humane euthanasia for reaching humane endpoints was recorded for each animal. Mice that remained alive at the end of the 24-week observation period were right-censored at 24 weeks. Survival probabilities were estimated using the Kaplan–Meier method, and survival distributions were compared between genotypes using the log-rank test. Sex-stratified analyses were also performed where applicable.

### Intraperitoneal glucose tolerance test

Intraperitoneal glucose tolerance tests (IPGTTs) were performed following a 6-h fasting period, during which mice had ad libitum access to water. Baseline blood samples were collected immediately before glucose administration. Glucose was then administered by intraperitoneal injection at a dose of 2 g/kg body weight. Blood samples were collected at 15, 30, 60, 90, 120, and 150 min after glucose administration, and blood glucose concentrations were determined using a OneTouch Verio Reflect® (LifeScan) glucose meter.

### Optomotor response test

Visual performance was assessed using the virtual reality optomotor test system (OptoMotry, CerebralMechanics), as previously described [8, 9]. Briefly, unrestrained mice were placed on a platform within the testing arena, where vertical black-and-white sine-wave gratings were projected onto the surrounding screens. A video camera mounted above the arena provided real-time monitoring of optomotor responses. Spatial frequency thresholds were determined for each eye at 100% contrast using a simple staircase procedure. The highest spatial frequency that elicited tracking behavior was defined as visual acuity. Contrast sensitivity was determined at spatial frequencies of 0.103, 0.192 and 0.272 cycles/degree using a staircase procedure in which contrast varied randomly, and is expressed as the inverse Michelson contrast.

### Positive scotopic threshold response and electroretinogram

After overnight dark adaptation, retinal electrophysiology was recorded using the Celeris system (Diagnosys, Lowell, MA, USA). Briefly, mice were anesthetized with ketamine (Anesketin, Eurovet, 75 mg/kg) and medetomidine (Domitor, Pfizer, 1 mg/kg), and pupils were dilated under dim red light using 0.5% tropicamide (Tropicol; Théa) and 15% phenylephrine hydrochloride (Phenylephrine; Théa). For both positive scotopic threshold response (pSTR) and flash electroretinography (ERG) recordings, eyes were alternately stimulated under fully dark-adapted conditions. Full-field ERG responses were recorded at a single flash intensity of 0.05 cd·s/m². Responses were averaged from 300 brief flashes, with an inter-sweep delay of 690 ms. To record pSTRs, a pair of lens electrodes was used, with the electrode on the contralateral eye serving as reference. Full-field pSTRs were averaged from 50 white-light flashes (6500 K) at a single-flash intensity of 0.0001 cd·s/m², with an inter-sweep delay of 1 s. ERG and pSTR amplitudes and latencies were determined using Espion v6.59.9 software (Diagnosys), as previously described [8, 10]. After recordings, anesthesia was reversed by intraperitoneal injection of atipamezole (1 mg/kg; Antisedan; Pfizer, New York, NY, USA), and eye ointment was applied to prevent corneal dehydration (Vidisic; Bausch + Lomb, Rochester, NY, USA).

### Design of base editor constructs

Adenine base editing was performed with ABE9 [11], a derivative of ABE8e [12] carrying the N108Q and L145T substitutions, which confine the editing window to one to two nucleotides at protospacer positions A5–A6.

The sgRNA used here was previously validated with ABE9 in human induced pluripotent stem cells carrying the equivalent *WFS1* nonsense variant. The murine *Wfs1* locus surrounding the p.Q670X codon was partially humanized by two silent substitutions (p.N663= and p.L666=), rendering the protospacer identical to the human sequence and allowing the same sgRNA to be used in both species. The target adenine lies at protospacer position A6, counting the PAM as positions 21–23. Spacer sequence: 5′ gTACTaCTGCCAGGTCAGTG 3′; sgRNA scaffold sequence: GTTTTAGAGCTAGAAATAGCAAGTTAAAATAAGGCTAGTCCGTTATCAACTTGAAAAAGTGGCACCGAGTCGGTGC.

Because the combined coding sequence of SpCas9-ABE9 exceeds the packaging capacity of a single AAV vector, the editor was split into N- and C-terminal fragments that reconstitute by split-intein–mediated protein trans-splicing, based on the split-intein ABE8 architecture of Alves et al. [13]. The N-terminal fragment was expressed under control of the human synapsin 1 (hSyn1) promoter in the first AAV2.2 vector; the second AAV2.2 vector encoded the C-terminal fragment, also under hSyn1 control, together with the sgRNA driven by a U6 promoter. Control vectors were AAV2.2-hSyn1-mCherry and AAV2.2-hSyn1-eGFP.

### AAV vector production

All AAV vectors were produced by Vector Biolabs (Malvern, PA, USA) in HEK293 cells using a helper virus-free system, purified by caesium chloride density gradient centrifugation, and titred by qPCR against the inverted terminal repeat. All vectors carried AAV2 inverted terminal repeats and an AAV2 capsid (AAV2/2) and were supplied in PBS containing 0.001% Pluronic F-68 and 5% glycerol, stored at −80 °C and protected from repeated freeze–thaw cycles. Vector purity exceeded 95% as assessed by SDS-PAGE with silver staining, with a VP1:VP2:VP3 ratio of 1:1:10, and all preparations were sterile by culture. Titres were 6.10 × 10¹² GC/ml for AAV2-hSyn1-N-term-ABE9-SpCas9, 1.30 × 10¹² GC/ml for AAV2-hSyn1-SpCas9-C-term-ABE9-U6-sgRNA, 9.42 × 10¹² GC/ml for AAV2-hSyn1-eGFP and 8.27 × 10¹² GC/ml for AAV2-hSyn1-mCherry; the proportion of genome-containing capsids was 35%, 38%, 35% and 34% respectively.

### In vitro validation base editor

Primary retinal cells were isolated from postnatal day 3-4 Tg/Tg mouse pups, as previously described [14]. The retinal cell suspension was seeded at a density of 200 000 cells per well in 24-well plates that were previously sequentially coated with poly-D-lysin (0.1 mg/ml in water, Merck) and laminin (2 µg/ml in DPBS, Merck), both overnight at room temperature. Cells were kept in a humidified incubator supplied with 5% CO2 at 37°C, and half of the medium was replaced every other day.

Retinal cells were transduced at 1 day in vitro (DIV) with AAV2.2 vectors carrying the split-intein base editor constructs diluted in complete neurobasal A medium (Neurobasal-A, Gibco; 2mM GlutaMAX, Gibco; 10 mM HEPES, Gibco; 2% B27, Gibco; 5 µM forskolin, Merck; 50 µg/ml gentamicin, Merck) at a final titre of 1.5 x 10^9^ GC/ml. Cells were lysed at DIV12 and genomic DNA was purified. Briefly, cells were lysed at 37°C using lysis buffer (1 M Tris-HCl, AppliChem; 0.5 M EDTA, Thermo Scientific; 10% SDS, Acros Organics; 5 M NaCl, Fisher Chemical; 2.5% Proteinase K, Thermo Scientific), proteins were salted-out using saturated NaCl (Fisher Chemical), gDNA was precipitated using isopropanol (Acros Organics), and the gDNA pellet was washed with 70% ice-cold ethanol. After drying the pellet, it was redissolved in nuclease-free water and stored at -80 °C until further use.

To determine the p.Q670X (CAA to TAG) mutation load, qPCR was performed on gDNA for the *Wfs1* gene with the following primers: 5’ CCCACATAGGAAGCCATACTA 3’ (forward) and 5’ AAGTCCCTGACGAAGAGC 3’ (reverse). The forward primer was designed to be allele-specific, with its 3′ end complementary to the p.Q670X mutation, thereby permitting exponential amplification only of the mutant allele. To account for differences in gDNA content per sample, qPCR was performed on the same gDNA sample for the *Syn1* gene using the following primers: 5’ GCCTGCCTGACCTTTCTATT 3’ (forward) and 5’ AGCACCTGAGACACTGAAAC 3’ (reverse). All qPCR reactions were performed in duplicate using SYBR Green master Mix and a CFX96 Touch Real-Real Time detection system (Bio-Rad) as previously described [15]. Duplicates were averaged and delta Ct values (Ct *Wfs1* – Ct *Syn1*) were computed.

### Intravitreal injection

Intravitreal injections were performed at 2 months of age, as previously described [16, 17]. Briefly, anesthetized mice were positioned under a surgical microscope, and a Hamilton syringe fitted with a 34G Hamilton needle was inserted into the nasal quadrant of the eye at the limbus. The needle was introduced at a 45° angle to avoid lens damage, and a total volume of 2 µl was injected. Following injection, mice were allowed to recover from anesthesia as described above.

### Tissue sampling and processing

Animals were euthanized by an overdose of sodium pentobarbital (60 mg/kg, Dolethal, Vetoquinol) and transcardial perfusion with 0.9% saline. Eyes intended for retinal flatmounts were fixated for 1 hour in 4% paraformaldehyde at room temperature, rinsed three times in phosphate-buffered saline (PBS), flatmounted and post-fixated for another hour in 4% PFA at room temperature. For cryosections, eyes were immersed in 4% PFA for one hour, transferred to an increasing sucrose series (10, 20, 30% sucrose in PBS) and embedded in optimal cutting temperature medium (Tissue-Tek, Lab Tech) prior to sectioning 10 µm thick sagittal sections. Eyes and optic nerves for Western blotting were snap frozen in liquid nitrogen and stored at -80 °C.

### Immunohistochemistry

For wholemount immunolabeling, retinal flatmounts were immersed in PBS containing 2% Triton X-100 and frozen at −80 °C for 15 min. The tissues were then incubated overnight at room temperature with rabbit anti-RBPMS (catalogue no. ab194213, Abcam; 1:250) and guinea pig anti-IBA1 (catalogue no. 234308, SYSY antibodies; 1:1,000). After washing in PBS with 2% Triton X-100, the wholemounts were incubated with the appropriate fluorophore-conjugated secondary antibodies. Fluorescence images were acquired using a Leica DM6 microscope (HC PL FLUOTAR L20X/0.40 CORR objective) and processed in ImageJ. RBPMS^+^ retinal ganglion cells were quantified using a previously validated automated counting procedure [18]. IBA1^+^ microglia were imaged using a Zeiss LSM 900 confocal microscope (Plan-Apochromat 20X/0.8 M27 objective). In each retinal quadrant, a 1024 × 1024-pixel field corresponding to 319.45 × 319.45 µm was randomly selected from the central, mid-peripheral, and peripheral retina. Maximum-intensity projections were generated separately for the inner retinal layers (retinal ganglion cell layer, inner plexiform layer, and inner nuclear layer) and for the outer retinal layers (outer plexiform layer and outer nuclear layer). Microglial density and morphological characteristics were quantified according to a previously established method [19]. For each mouse, the reported data point represents the mean value obtained across all analyzed fields.

Cryosections were dried and rehydrated in distilled water. Sections were blocked with pre-immune donkey serum for 2 hours (PID, 1:5, ThermoFisher), followed by overnight incubation at room temperature with rabbit anti-WFS1 (catalogue no. ab259362 [ERP23801-91], Abcam, 1:250) or rabbit anti-HOMER1 (catalogue no. 160 003, Synaptic Systems, 1:500) antibodies. Fluorescent labelling was performed using a fluorescein tyramid signal amplification kit (PerkinElmer). Sections were imaged using a Leica DM6 microscope (HC PL FLUOTAR L20X/0.40 CORR objective). The HOMER1-immunopositive area was measured in the inner plexiform layer, on five sections per mouse (including the central section containing the optic nerve head, and the sections located 210 and 420 μm anterior/posterior), over a distance of 300 μm, at four locations per section.

### Western blotting

Samples were homogenized in lysis buffer (150 mM NaCl, 50 mM Tris-HCl, 10 mM CaCl₂ dihydrate, 1% Triton X-100, and 0.05% BRIJ-35) with EDTA-free protease inhibitor cocktail (Roche Applied Science). Western blotting was performed as previously reported [9]. Briefly, retina and optic nerve samples, comprising 30 µg and 20 µg of total protein, respectively, were resolved on 4–12% Bis-Tris gels and transferred to PVDF membranes. The membranes were blocked for 2 h in TBST containing 15% milk powder and subsequently incubated overnight with rabbit anti-BiP (catalogue no. 3183, Cell Signaling

Technology; 1:1,000 for retina and 1:500 for optic nerve), mouse anti-CHOP (catalogue no. 895, Cell Signaling Technology; 1:1,000 for retina and 1:500 for optic nerve), rabbit anti-WFS1 (catalogue no. ab259362 [ERP23801-91], Abcam, 1:2,000 for retina) or mouse anti-β actin (catalogue no. ab8227, Abcam, 1:2000 for retina) antibodies. Immunoreactive bands were detected using horseradish peroxidase-conjugated secondary antibodies and a luminol-based enhanced chemiluminescence system. Each lysate was analyzed in at least two independent technical replicates. Band intensities were normalized to total protein levels determined using SWIFT Membrane Stain (G-Biosciences) and expressed as a percentage of the value measured in the naïve condition.

### Statistics

All analyses were performed using the original, non-saturated micrographs. For presentation purposes, linear contrast adjustments were applied consistently to all images within the same comparison. Statistical analyses included ANOVA, Student’s or Welch’s t-tests, and Mann–Whitney U-tests, as appropriate. Data distribution was assessed using the Shapiro–Wilk test. For non-normally distributed datasets, group medians were compared using the Kruskal–Wallis test followed by Mann–Whitney U-tests, whereas normally distributed data were analyzed using Welch’s ANOVA. Statistical significance was defined as *p* ≤ 0.05. Analyses were conducted in GraphPad Prism version 10.0.0, and graphs display individual data points.

## Results

### Wolfram syndrome mice exhibit increased mortality, impaired weight gain, and glucose intolerance

We first characterized the systemic phenotype of the novel transgenic Wolfram syndrome mouse, carrying a homozygous nonsense mutation introducing a premature stop codon at aminoacidic position 670 (p.Q670X) as well as two silent point mutations (p.N663= and p.L666=) that partially humanize the *Wfs1* gene (Figure 1A). Survival, body weight, and glucose tolerance were assessed as measures of overall viability, growth, and metabolic dysfunction, respectively. Glucose intolerance was used as a functional proxy for the diabetic phenotype, a defining diagnostic feature of Wolfram syndrome [2].

**Figure 1.**
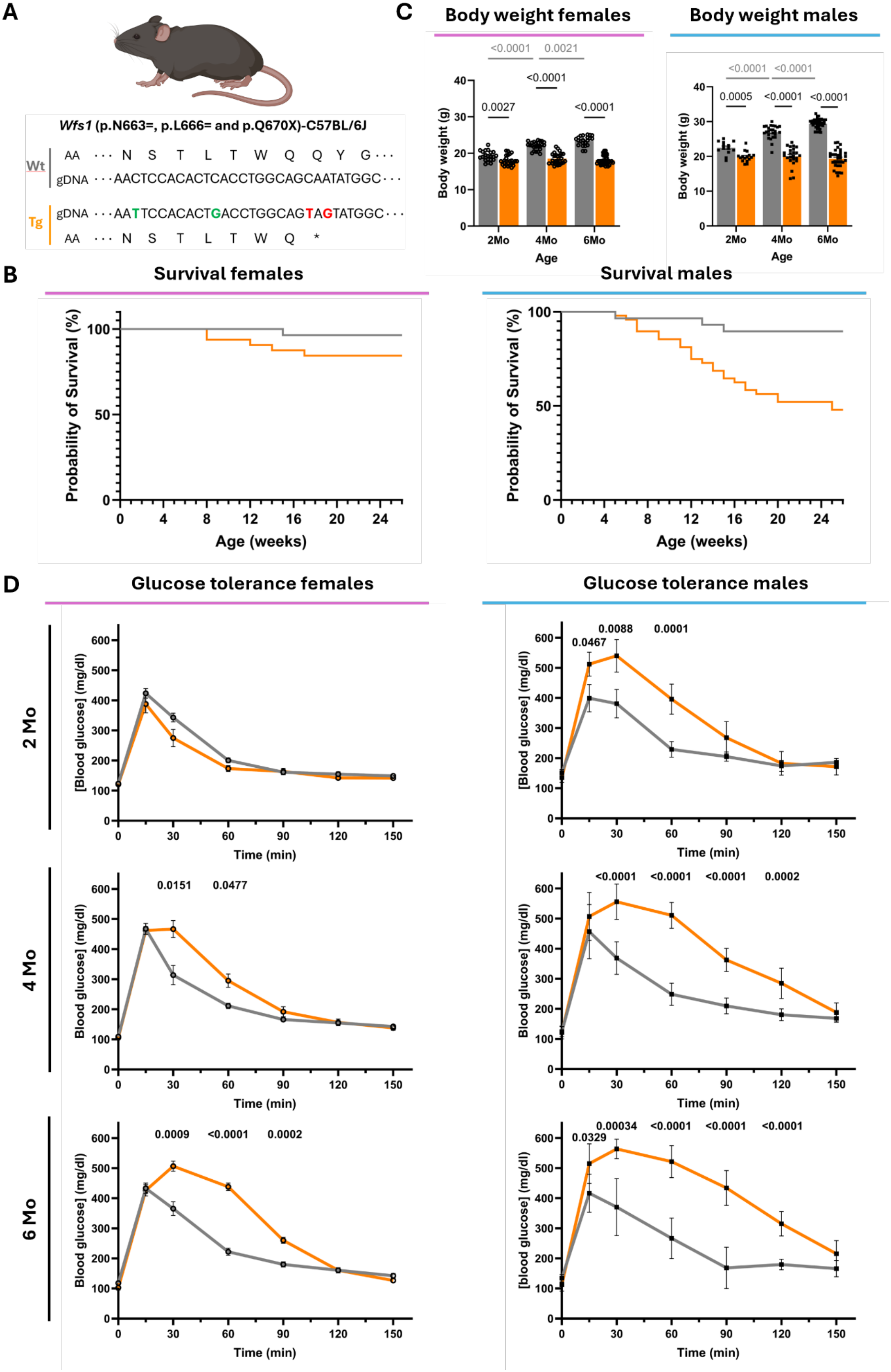
Systemic characterization of the Wfs1 p.Q670X Wolfram syndrome mouse model reveals differences in survival, body weight gain, and glucose tolerance. **(A)** Schematic representation of the partially humanized *Wfs1* allele, containing two silent point mutations and one nonsense mutation that introduces a premature stop codon at amino acid position 670 (p.Q670X). Created with assets from BioRender.com. **(B)** Kaplan–Meier survival curves for female and male mice. Homozygous mice showed reduced survival relative to wild-type controls, with a more pronounced mortality phenotype in males. By 4 months of age, mortality reached approximately 15% in females and 50% in males. **(C)** Body weight of wild-type and homozygous *Wfs1* p.Q670X mice at 2, 4, and 6 months of age in females and males. Wild-type mice gained weight across the evaluated period, whereas homozygous mice maintained a relatively constant body weight, consistent with impaired weight gain. **(D)** Intraperitoneal glucose-tolerance tests performed in female and male mice at 2, 4, and 6 months of age, respectively. Female homozygous mice showed impaired glucose tolerance from 4 months of age, with further deterioration at 6 months. Male homozygous mice exhibited impaired glucose tolerance as early as 2 months. Grey denotes wild-type mice and orange denotes homozygous *Wfs1* p.Q670X mice. Body-weight data are shown as individual animals with summary bars, and glucose-tolerance data are presented as mean ± SEM. Exact *P* values are indicated in the graphs.

We first assessed survival and observed a sex-dependent mortality phenotype. By 4 months of age, approximately 15% of female Tg/Tg mice had died, compared to 50% of Tg/Tg males, indicating substantially greater mortality in males (Figure 1B). We next assessed longitudinal body weight progression. Wild type mice gained weight steadily throughout the evaluated period, whereas Tg/Tg mice maintained a relatively constant body weight (Figure 1C). Although the homozygous *Wfs1* p.Q670X mutants did not exhibit weight loss, their failure to gain weight suggests impaired growth. Finally, we assessed glucose tolerance at different ages. Female Tg/Tg mice developed impaired glucose tolerance by 4 months of age, with a further deterioration observed at 6 months (Figure 1D). In contrast, male Tg/Tg mice already exhibited glucose intolerance at 2 months of age and progressed to more severely affect blood glucose levels by 6 months of age (Figure 1D). These findings reveal sex-dependent differences in the onset and extent of metabolic dysfunction, with males displaying an earlier and more severe phenotype than females.

Collectively, these findings establish that homozygous *Wfs1* p.Q670X mice develop a systemic phenotype characterized by reduced survival, impaired body weight gain, and age-dependent glucose intolerance. The earlier onset and greater severity of mortality and metabolic dysfunction in males further indicate a sexual dimorphism in disease phenotype.

### Wfs1 p.Q670X knock-in mice display progressive vision loss and neuronal dysfunction

We next evaluated visual function because optic atrophy, together with diabetes mellitus, constitutes a principal diagnostic feature of Wolfram syndrome and commonly emerges early in the disease course [2]. Visual performance was assessed using the optomotor response, while retinal neuronal function was examined using the positive scotopic threshold response (pSTR) and electroretinography (ERG).

Optomotor testing revealed a sex-dependent visual phenotype. Female Tg/Tg mice showed a marked reduction in spatial frequency threshold from 4 months of age, followed by a progressive decline at later ages. Male Tg/Tg mice also exhibited a pronounced reduction in spatial frequency threshold at 4 months, but this impairment remained relatively stable thereafter. The sexual dimorphism was even more apparent in contrast sensitivity measurements. From 6 months of age, female Tg/Tg mice required progressively higher contrast to distinguish the gratings, whereas no significant genotype-dependent difference was detected in males (Figure 2A).

**Figure 2.**
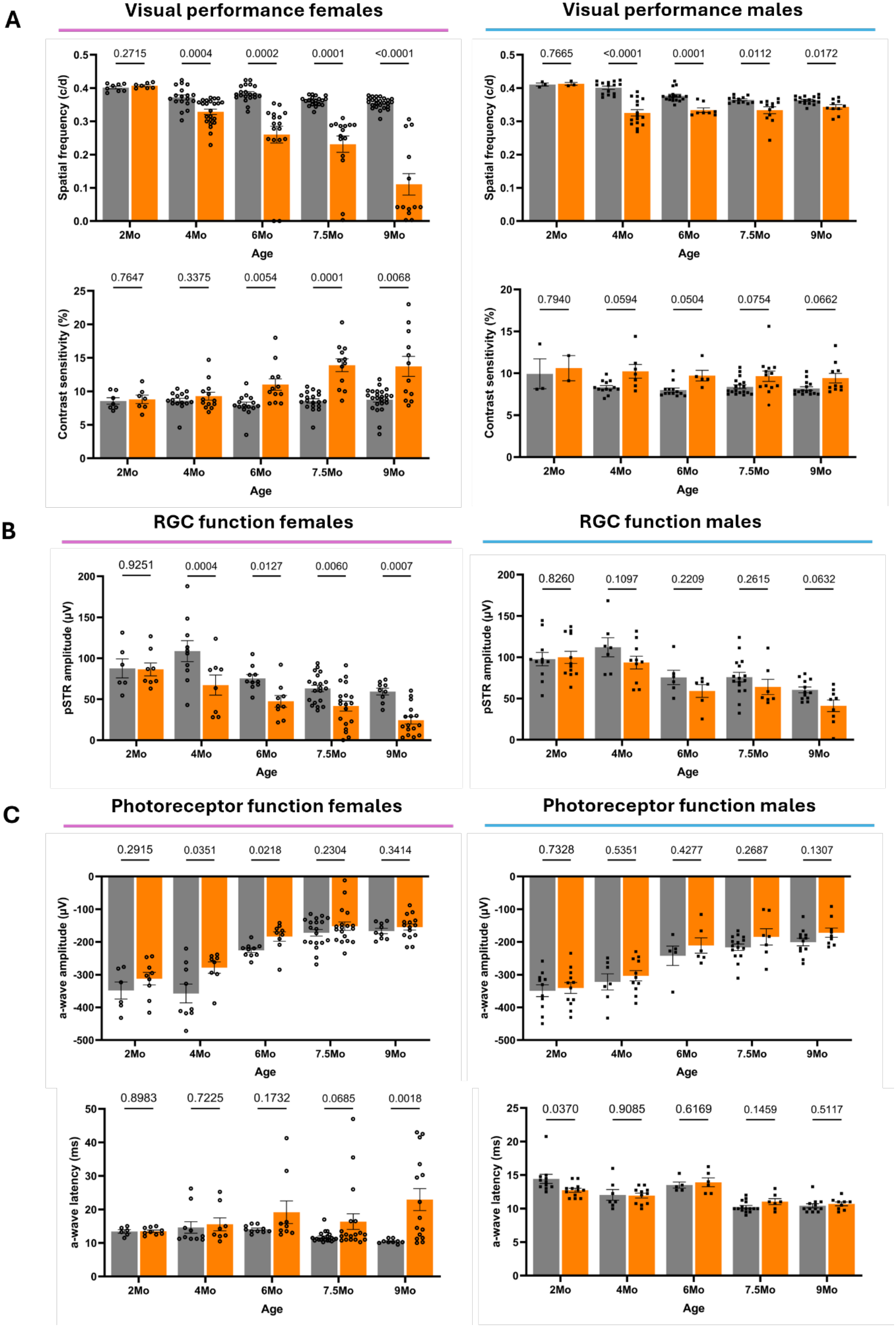
Homozygous *Wfs1* p.Q670X mice exhibit sex-dependent visual and retinal dysfunction. **(A)** Optomotor assessment of spatial frequency thresholds in female and male wild-type and homozygous *Wfs1* p.Q670X mice at 2, 4, 6, 7.5, and 9 months of age. Female homozygous mice displayed a marked reduction in spatial frequency threshold from 4 months onward, with progressive deterioration at later ages. Male homozygous mice also showed reduced spatial frequency thresholds from 4 months of age, although the deficit remained comparatively stable thereafter. Female homozygous mice required progressively greater contrast from 6 months of age, whereas no significant genotype-dependent differences were detected in males. **(B)** Positive scotopic threshold response (pSTR) amplitudes in female and male mice as a measure of retinal ganglion cell function. Female homozygous mice showed significantly reduced pSTR amplitudes from 4 months of age, while males showed no significant genotype effect, although a trend toward reduced amplitudes was evident at 9 months. **(C)** Scotopic ERG a-wave amplitudes in female and male mice as a measure of photoreceptor function. Female homozygous mice displayed altered a-wave amplitudes at 4 and 6 months of age, whereas no significant genotype-dependent differences were observed in males. Scotopic ERG a-wave latencies in female and male mice. Female homozygous mice exhibited prolonged a-wave latency at 9 months of age, while no corresponding genotype effect was detected in males. Grey denotes wild-type mice and orange denotes homozygous *Wfs1* p.Q670X mice. Data are presented as individual animals with mean ± SEM. Exact *P* values are shown above the corresponding comparisons.

We next examined the function of specific retinal neuronal populations. Retinal ganglion cell function was assessed using the pSTR. Female Tg/Tg mice displayed significantly reduced pSTR amplitudes from 4 months of age, consistent with retinal ganglion cell dysfunction (Figure 2B). In contrast, male Tg/Tg mice showed no significant genotype-dependent difference, although a trend toward reduced retinal ganglion cell function was observed at 9 months of age (Figure 2B). Photoreceptor function was subsequently evaluated using the ERG a-wave. Female Tg/Tg mice exhibited altered a-wave amplitudes at 4 and 6 months of age, indicative of photoreceptor dysfunction, whereas no significant a-wave abnormalities were detected in Tg/Tg males (Figure 2C). At 9 months, a-wave amplitudes in female Tg/Tg mice were no longer distinct from those of Wt/Wt littermates; however, a-wave latency was significantly prolonged, suggesting persistent abnormalities in the photoreceptor response (Figure 2C). No significant genotype-dependent differences were observed in pSTR latency, b-wave amplitude, or oscillatory potentials (Figure S1).

Collectively, these findings demonstrate progressive visual and retinal dysfunction in homozygous *Wfs1* p.Q670X mice, with functional deficits involving both retinal ganglion cells and photoreceptors. Notably, the less pronounced phenotype in males may reflect survival bias due to higher mortality among more severely affected males.

### ER stress as a potential driver of retinal dysfunction and glial reactivity in Wfs1 p.Q670X mice

To investigate mechanisms that may underlie the visual dysfunction observed in *Wfs1* p.Q670X mice, we assessed markers of ER stress together with structural and cellular changes in the retina and optic nerve. As WFS1 is involved in maintaining ER homeostasis, disruption of WFS1 function may induce a cellular stress response that compromises retinal ganglion cell function. We therefore examined the ER stress markers BiP and CHOP, retinal ganglion cell survival, and responses of retinal glial populations, including microglia.

At 6 months of age, BiP, a marker of adaptive ER stress, was significantly increased in both the retina and optic nerve of homozygous *Wfs1* p.Q670X mice (Figure 3A), whereas CHOP, a mediator of ER stress-induced apoptosis, remained unchanged (Figure 3B). Notably, the fold increase for BiP was substantially greater in the optic nerve than in the retina, suggesting a more pronounced stress response within retinal ganglion cell axons than within their retinal somata (Figure 3A). Consistent with these findings, and despite the clear visual and retinal ganglion cell functional deficits (Figure 2A,B), no significant loss of retinal ganglion cells was detected in Tg/Tg mice at 6, 7.5, or 9 months of age (Figure 3C) and also the immunopositive area of the postsynaptic marker HOMER1 in the inner plexiform layer of the retina remained unchanged at 6 months of age (Figure 3E).

**Figure 3.**
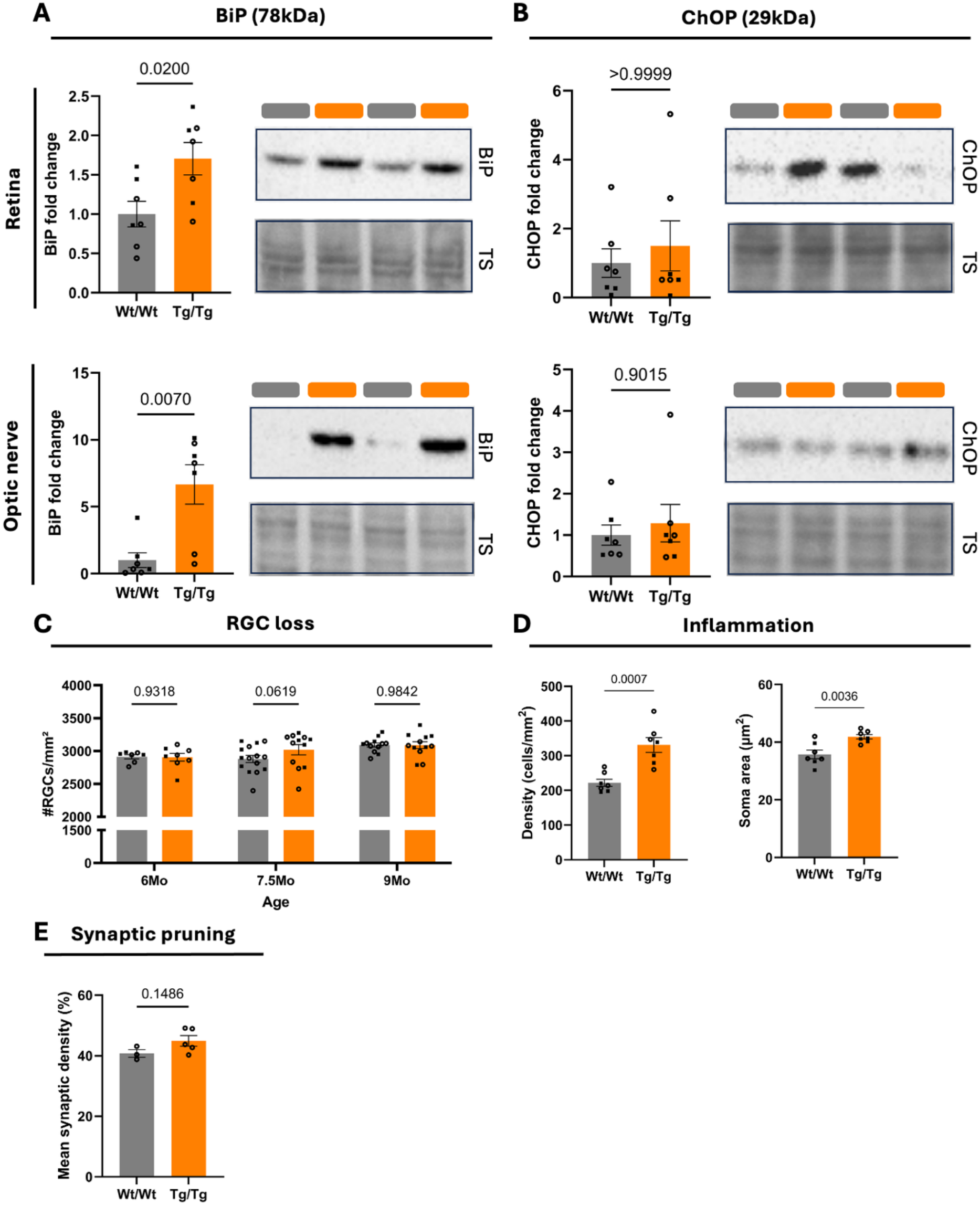
ER stress and microglia reactivity occur in the absence of retinal ganglion cell loss in homozygous *Wfs1* p.Q670X mice. **(A,B)** Quantification of ER stress markers BiP and CHOP in the retina and optic nerve of 6-month-old wild-type (Wt/Wt) and homozygous *Wfs1* p.Q670X (Tg/Tg) mice. BiP expression was significantly increased in the retina and, to a greater extent, in the optic nerve of Tg/Tg mice (A). CHOP expression remained unchanged in both the retina and optic nerve (B). Representative immunoblots and corresponding total protein staining used for normalization are shown alongside the quantifications. **(C)** Retinal ganglion cell density at 6, 7.5, and 9 months of age. No significant genotype-dependent reduction in retinal ganglion cell density was detected at any evaluated age. **(D)** Quantification of retinal microglial density and soma area at 6 months of age. Tg/Tg mice exhibited increased microglial density and enlarged somata, consistent with a reactive microglial phenotype. **(E)** Quantification of HOMER1-immunopositive synaptic density at 6 months of age, showing no significant difference between genotypes. Grey denotes Wt/Wt mice and orange denotes Tg/Tg mice. Data are presented as individual animals with mean ± SEM.

Nevertheless, the retina exhibited a marked glial response. Homozygous mutant mice showed increased microglial density together with increased soma area at the age of 6 months, indicative of microglia reactivity (Figure 3D).

Collectively, these findings indicate that visual dysfunction in *Wfs1* p.Q670X mice is associated with ER stress, particularly within the optic nerve, and with pronounced microglial reactivity. These changes occur in the absence of measurable retinal ganglion cell or synaptic loss, supporting a model in which early functional impairment and axonal stress precede overt neurodegeneration.

### In vitro validation of sgRNA- and ABE3-mediated correction in retinal cells

Before proceeding to *in vivo* base editing experiments, we first evaluated whether the selected sgRNA and ABE9 combination could correct the *Wfs1* p.Q670X mutation in murine retinal cells. The sgRNA has previously been validated together with ABE9 in human induced pluripotent stem cells carrying the same mutation. Because the corresponding region of the murine *Wfs1* locus was partially humanized in the *Wfs1* p.Q670X mouse model, the same sgRNA could be used. To overcome AAV cargo limitations, the base editor was split into two fragments that are reconstituted through split-intein-mediated protein trans-splicing, based on a split-intein ABE8 construct from Alves *et al*. [13]

Primary retinal cell cultures were prepared from postnatal day 3-4 Tg/Tg pups and transduced *in vitro* with a 1:1 mix of two AAV2.2 vectors encoding either the split-intein ABE9 and sgRNA under control of the human synapsin 1 promotor (ABE) or *AAV2.2hSyn1-mCherry* and *AAV2.2hSyn1-eGFP* (control). Cells were maintained for 12 days *in vitro* to allow gene editing, a timepoint at which fluorescent imaging of the control conditions shows clear transduction (Figure 4D), before genomic DNA was collected (Figure 4A, B).

**Figure 4.**
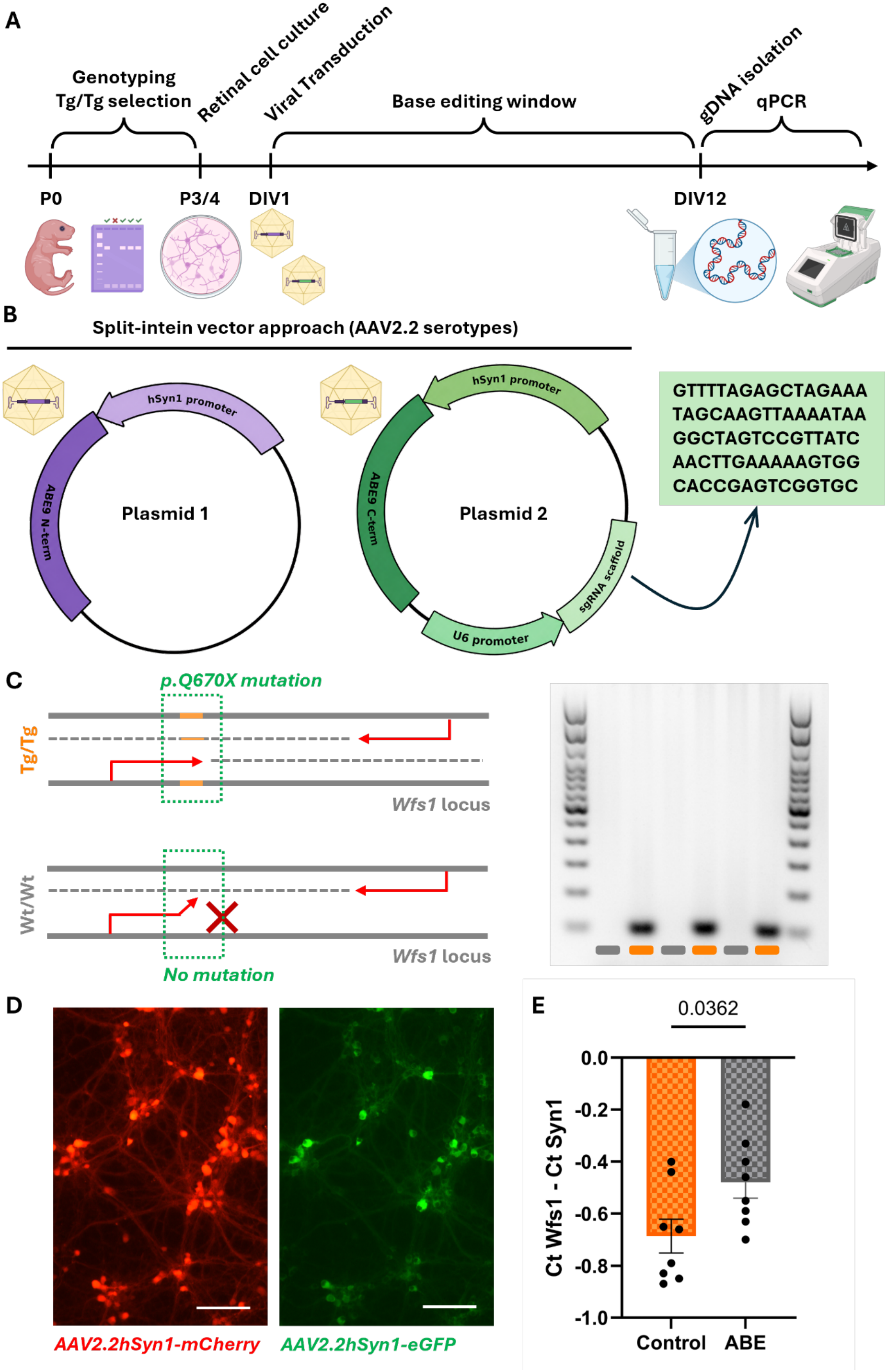
In vitro validation of split-intein ABE9-mediated correction of the *Wfs1* p.Q670X mutation in primary retinal cultures. **(A)** Experimental workflow. Primary retinal cell cultures were prepared from postnatal day 3–4 homozygous *Wfs1* p.Q670X (Tg/Tg) mice and transduced with AAV2.2 vectors carrying the split-intein adenine base editor (ABE) or a mix of AAV2.2 vectors expressing mCherry or eGFP, all with the human synapsin 1 (*hSyn1*) promoter. Cultures were maintained for 12 days before genomic DNA isolation and allele-specific qPCR analysis. Created using assets from BioRender.com **(B)** Schematic representation of the dual-AAV split-intein ABE9 system. The N-terminal ABE9 fragment with *hSyn1* promoter was encoded in the first vector, whereas the second vector encoded the C-terminal ABE9 fragment with *hSyn1* promoter together with the U6-driven sgRNA targeting the partially humanized *Wfs1* sequence surrounding the p.Q670X mutation. **(C)** Schematic of the allele-specific PCR strategy. The forward primer was designed to selectively amplify the p.Q670X allele by positioning its 3′ terminal nucleotide over the mutation site, enabling efficient PCR amplification only when the nonsense variant was present. Representative picture of agarose gel electrophoresis, confirming allele-specific PCR amplification. **(D)** Representative fluorescence images of primary retinal cultures transduced with AAV2.2-hSyn1-mCherry and AAV2.2-hSyn1-eGFP, demonstrating neuronal transduction by the AAV2.2-hSyn1 vectors. Scale bars = 100 µm. **(E)** Allele-specific qPCR analysis of genomic DNA isolated from control and ABE9-treated retinal cultures. A more positive ΔCt value in ABE9-treated cultures indicates reduced amplification of the mutant allele and therefore a lower p.Q670X mutation load. Data are presented as individual cultures with mean ± SEM.

Editing efficacy was assessed using a mutation-specific qPCR assay. The forward primer was designed with its 3′ end complementary to the p.Q670X mutant nucleotide, thereby permitting efficient amplification only when the mutant allele was present (Figure 4C). Loss of the mutation was therefore expected to reduce target amplification. ΔCt values were calculated as Ct_*Wfs1*_ − Ct_*Syn1*_ to normalize for differences in genomic DNA input, and ABE samples showed a more positive ΔCt value than control samples, indicating reduced amplification of the mutant *Wfs1* allele and, consequently, a lower mutation load (Figure 4E).

Together, these findings demonstrate that the split-intein ABE9 and selected sgRNA are functionally active in primary murine retinal cells and capable of correcting the *Wfs1* p.Q670X mutation *in vitro*.

### In vivo adenine base editing improves visual function in female Wfs1 p.Q670X mice

Having established that the split-intein ABE9 and sgRNA could correct the *Wfs1* p.Q670X mutation in cultured retinal cells, we next evaluated the therapeutic potential *in vivo*. Intravitreal delivery of AAV2.2 vectors with a h*Syn1* promotor was selected to achieve high transduction efficiency of retinal ganglion cells, which displayed the most pronounced functional deficit in this study and would also be the target cell population in Wolfram syndrome patients. Only female Tg/Tg mice were included in the *in vivo* experiments because they exhibit the most pronounced and progressive visual phenotype.

Because efficient split-intein-mediated base editor reconstruction requires co-transduction of individual cells with both AAV vectors, we first quantified dual vector co-transduction efficiency *in vivo*. *AAV2.2hSyn1-mCherry* and *AAV2.2hSyn1-eGFP* vectors were co-injected, and quantification of reporter protein expression in RBPMS+ retinal ganglion cells showed that 71% were co-transduced, supporting the feasibility of using the split-intein ABE9 approach (Figure S2).

We subsequently administered the dual AAV split-intein ABE9 system by intravitreal injection to 2-month-old female Tg/Tg *Wfs1* p.Q670X mice and assessed visual and retinal function at 4, 6, and 7.5 months of age (Figure 5A,B). ABE treatment restored visual acuity to wild type levels at 4 months of age and maintained significant improvement over untreated Tg/Tg controls at 6 and 7.5 months, despite a modest decline relative to Wt/Wt at later ages (Figure 5C). ABE treatment restored retinal ganglion cell function, with pSTR responses significantly improved over untreated Tg/Tg controls and reaching wild type levels at all ages studied (Figure 5D). Photoreceptor function remained impaired at 4 months, with ABE-treated Tg/Tg mice differing from both untreated Tg/Tg and Wt/Wt controls. By 6 and 7.5 months, however, responses improved relative to untreated Tg/Tg controls and reached wild type levels (Figure 5E). This delayed improvement may reflect indirect preservation of photoreceptor function rather than direct editing, given the predominant targeting of inner retinal neurons by the AAV2.2 vector with hSyn1-driven transgene expression.

**Figure 5.**
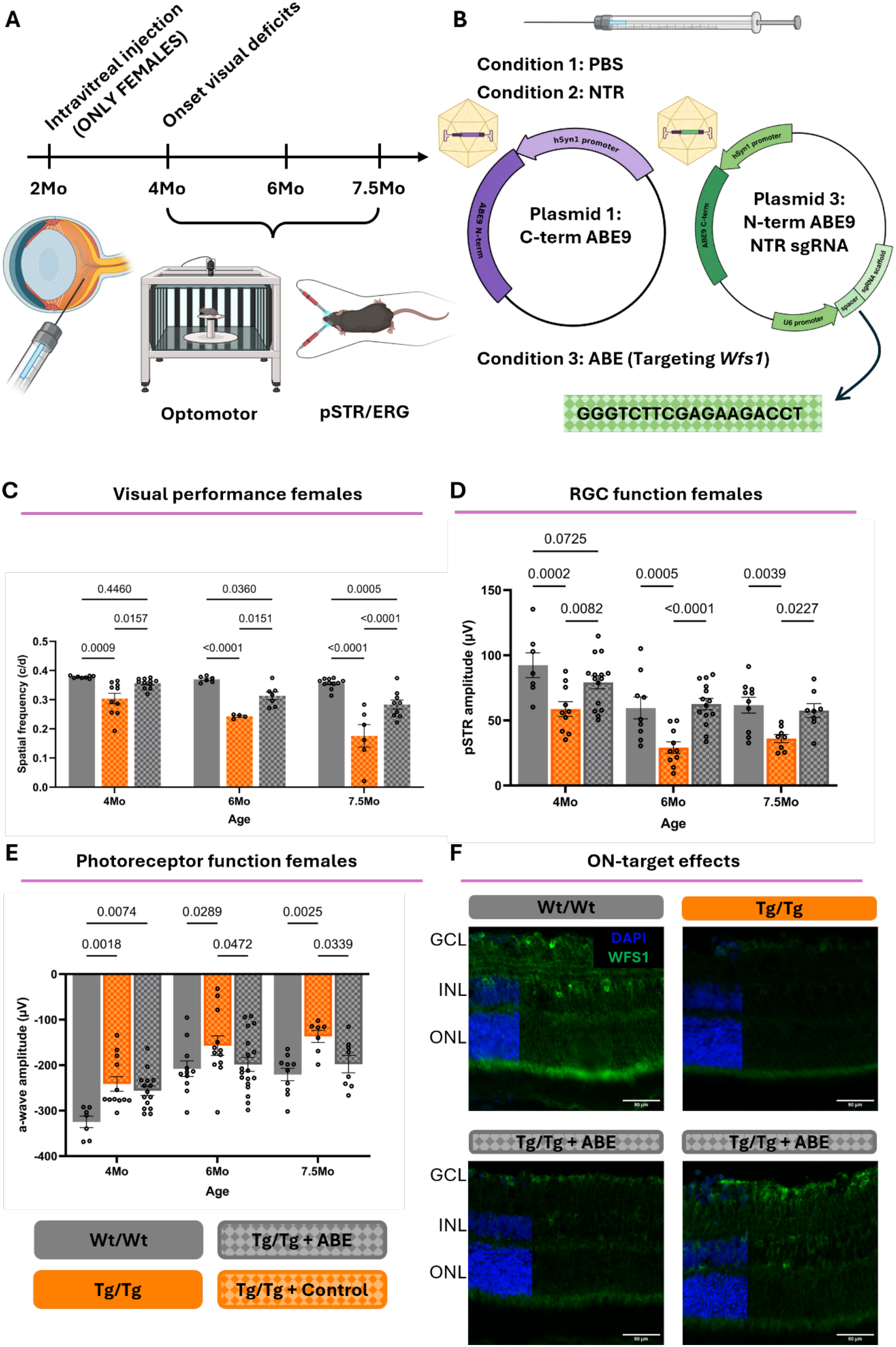
In vivo split-intein adenine base editing improves visual and retinal function and restores WFS1 expression in female *Wfs1* p.Q670X mice. **(A)** Schematic overview of the experimental workflow. Female homozygous *Wfs1* p.Q670X mice received an intravitreal injection at 2 months of age and underwent longitudinal assessment of visual and retinal function at 4, 6, and 7.5 months. **(B)** Schematic representation of the dual-AAV2.2 split-intein ABE9 system. The N-terminal and C-terminal ABE9 fragments were expressed under control of the hSyn1 promoter, while the sgRNA targeting the partially humanized *Wfs1* p.Q670X locus was driven by the U6 promoter. **(C)** Spatial frequency thresholds measured by optomotor response in wild-type (Wt/Wt), untreated homozygous (Tg/Tg), control-vector-treated homozygous (Tg/Tg + Control), and ABE-treated homozygous (Tg/Tg + ABE) mice. ABE treatment improved visual acuity at all evaluated ages, reaching values close to wild-type levels at 4 months and remaining significantly higher than in control-treated homozygous mice at 6 and 7.5 months. **(D)** Positive scotopic threshold response (pSTR) amplitudes as a measure of retinal ganglion cell function. ABE-treated mice showed significantly improved pSTR amplitudes compared with control-treated homozygous mice and were not significantly different from wild-type mice. **(E)** Scotopic ERG a-wave amplitudes as a measure of photoreceptor function. At 4 months, ABE-treated mice remained significantly different from both wild-type and control groups. At 6 and 7.5 months, a-wave amplitudes were improved relative to control-treated homozygous mice and were no longer significantly different from wild-type values. **(F)** Representative retinal immunofluorescence images showing WFS1 expression in Wt/Wt, Tg/Tg, and ABE-treated Tg/Tg mice. WFS1 immunoreactivity was readily detected in the ganglion cell layer and inner nuclear layer of wild-type retinas, was nearly absent in untreated homozygous mice, and increased following ABE treatment. Nuclei are labeled with DAPI. Scale bars, 50 μm. Data are shown as individual animals with mean ± SEM. Exact *P* values are indicated above the corresponding comparisons.

Immunohistochemical analysis further showed robust WFS1 expression in neurons within the ganglion cell layer and inner nuclear layer of Wt/Wt retinas, whereas WFS1 was nearly absent in untreated Tg/Tg retinas. Following ABE treatment, a clear increase in WFS1 immunoreactivity was observed in Tg/Tg mice, consistent with restoration of protein expression after correction of the p.Q670X mutation (Figure 5F).

Collectively, these findings indicate that *in vivo* delivery of a split-intein ABE9 restores WFS1 expression and improves visual and retinal function in female Tg/Tg *Wfs1* p.Q670X mice. Although visual performance continued to decline at later ages, disease progression was delayed and functional vision was preserved up till 5.5 of months of treatment. This incomplete restoration of visual function likely reflects limited co-transduction and restricted cellular targeting, as approximately 70% of retinal ganglion cells were co-transduced, while photoreceptors were not directly targeted.

## Discussion

Here, we combined disease modeling and therapeutic genome editing to evaluate whether mutation-specific correction of Wolfram syndrome-associated optic neuropathy can preserve visual function. Although Wolfram syndrome is a multisystem disorder, the eye represents an attractive target for therapeutic genome editing because of its accessibility, compartmentalized delivery, and the ability to monitor treatment responses longitudinally using established structural and functional outcome measures. Homozygous *Wfs1* p.Q670X mice developed systemic manifestations of Wolfram syndrome, including reduced survival, impaired body weight gain, and glucose intolerance. Diabetes mellitus and optic atrophy are the defining clinical features of Wolfram syndrome, while neurological, auditory, and endocrine manifestations emerge with disease progression [2, 5]. Notably, the systemic and ocular phenotypes in our model showed a clear sexual dimorphism: Tg/Tg males displayed earlier glucose intolerance and greater mortality, whereas Tg/Tg females developed more pronounced and progressive visual dysfunction. These observations highlight the importance of sex as a biological variable in preclinical studies of Wolfram syndrome and suggest an apparent dissociation between systemic and ocular disease severity, although this may reflect selection bias resulting from the higher mortality of severely affected males.

Beyond characterizing the disease phenotype, this model provides insight into the temporal relationship between retinal dysfunction and neurodegeneration. Visual deficits were detected before measurable retinal ganglion cell loss. Female Tg/Tg mice showed a progressive reduction in spatial frequency thresholds, impaired contrast sensitivity, and reduced pSTR amplitudes, despite preservation of retinal ganglion cell density up to 9 months of age. This temporal dissociation indicates that neuronal dysfunction precedes overt cell death and may therefore define a therapeutic window during which retinal function remains recoverable. Clinical studies similarly suggest that retinal dysfunction and structural abnormalities emerge early in Wolfram syndrome, whereas substantial ganglion cell loss becomes more evident later in disease progression [5, 6]. Wolframin is expressed in both retinal ganglion cells and optic nerve glial cells, suggesting that dysfunction in neuronal somata, axons, and supporting glia may collectively contribute to optic atrophy [20]. Together, these observations identify a pre-degenerative disease stage that may be particularly amenable to therapeutic intervention.

The molecular findings support a model in which early retinal dysfunction is associated with disrupted ER homeostasis and activation of an adaptive stress response, rather than widespread neurodegeneration. BiP, an ER chaperone involved in protein folding and a key regulator of the unfolded protein response, was significantly increased in both the Tg/Tg retina and Tg/Tg optic nerve, whereas CHOP, which is more prominently associated with prolonged or unresolved ER stress and pro-apoptotic signaling, remained unchanged. This expression profile suggests activation of compensatory mechanisms aimed at restoring ER proteostasis without overt engagement of the CHOP-mediated maladaptive stress response. Previous studies in WFS1-deficient mice have likewise demonstrated retinal ER stress and visual impairment, supporting disruption of ER homeostasis as an important component of the ocular phenotype [9, 21]. The considerably larger BiP increase within the optic nerve than within the retina may indicate that retinal ganglion cell axons or optic nerve glia are particularly vulnerable to WFS1 deficiency. This interpretation is consistent with the preservation of retinal ganglion cell somata and with the proposed contribution of both optic nerve glia and retinal ganglion cells to Wolfram syndrome-associated optic atrophy [20]. Nevertheless, direct assessment of axonal integrity and transport will be required to establish whether axonal pathology precedes somal degeneration in this model.

Retinal dysfunction was further accompanied by microglial reactivity, suggesting that disrupted proteostasis and neuroinflammatory responses emerge before overt neurodegeneration. Retinal gliosis has also been reported in other WFS1-deficient rodent models, suggesting that these responses are reproducible features of WFS1-associated retinal pathology [22]. Although glial activation may initially support tissue homeostasis, persistent activation could promote chronic inflammation and exacerbate neuronal dysfunction. The preservation of the postsynaptic marker HOMER1 in Tg/Tg animals at 6 months suggests that gross synaptic organization remains intact, although more subtle alterations in synaptic connectivity cannot be excluded. Collectively, these findings support a model in which adaptive ER-stress responses, glial activation, and neuronal dysfunction precede measurable retinal ganglion cell loss.

The identification of a pre-degenerative disease stage characterized by functional impairment rather than irreversible neuronal loss provided a strong rationale for evaluating mutation correction by adenine base editing. Our therapeutic experiments provide proof of concept that direct correction of the p.Q670X mutation can improve retinal function *in vivo*. Dual AAV split-intein systems provide a practical solution for delivering base editors whose coding sequences exceed the packaging capacity of a single AAV vector [23, 24]. In the present study, 71% of transduced retinal ganglion cells received both vectors, indicating that a substantial fraction of the target cell population was capable of reconstituting a functional editor. Following intravitreal delivery, ABE-treated Tg/Tg mice showed increased WFS1 protein expression, improved visual acuity, and normalization of retinal ganglion cell function as measured by pSTR. Notably, substantial functional benefit was achieved despite incomplete cellular correction, suggesting that complete editing of the target population may not be required to obtain meaningful therapeutic benefit. Therapeutic efficacy was evaluated in Tg/Tg females because they exhibit the most pronounced ocular phenotype in this model; hence, whether similar responses can be achieved in males remains to be determined.

Importantly, treatment was administered before extensive retinal degeneration had occurred, and the observed efficacy therefore likely reflects intervention during a period of retained neuronal viability. The findings support the concept that early correction of the underlying genetic defect can preserve retinal function before substantial cell loss develops. Whether comparable benefit can be achieved after the onset of more advanced pathology remains unknown and will be critical for defining the clinically relevant therapeutic window in Wolfram syndrome.

Despite these therapeutic benefits, visual function continued to decline gradually at later time points. The improvement in photoreceptor responses was unexpected because the hSyn1-driven AAV2.2 vector strategy primarily targets inner retinal neurons rather than photoreceptors. This effect may therefore reflect secondary benefits arising from improved inner retinal function or preservation of retinal circuitry rather than direct photoreceptor editing. Future studies combining cell type-resolved editing analyses with electrophysiological and histological analyses will be required to distinguish direct from indirect rescue mechanisms. More broadly, the extent of functional recovery likely reflects limited co-transduction and restricted cellular targeting, leaving approximately 30% of targeted retinal ganglion cells, together with other disease-relevant retinal and optic nerve cell populations, genetically uncorrected. Compact base editors that fit within a single AAV could circumvent the need for dual vector co-transduction and have shown editing efficiencies comparable to or exceeding those of split-intein systems *in vivo* [25]. Capsids with broader or cell type-selective tropism, combined with alternative promoters, may further expand therapeutic coverage, although broader expression must be balanced against the risk of off-target activity in non-target cell populations.

The translational implications of these findings are particularly compelling because the retina represents a uniquely tractable target for in vivo gene editing. Unlike many affected organs in Wolfram syndrome, the retina can be accessed through local administration, thereby limiting systemic exposure, and treatment responses can be monitored repeatedly using non-invasive structural and functional outcome measures. As optic atrophy represents one of the earliest and most disabling manifestations of the disease, preservation of retinal function may provide meaningful clinical benefit even in the absence of correction of all systemic features.

Although these findings support the therapeutic potential of base editing for Wolfram syndrome, important delivery and safety barriers remain before clinical translation. Ocular immune privilege does not completely prevent immune responses to AAV. Intravitreal AAV administration can induce local inflammation and systemic anti-capsid antibodies, and the magnitude of these responses depends on capsid, dose, administration route, and host-specific factors [26–28]. Pre-existing neutralizing antibodies can markedly reduce transduction efficiency, even in the eye, and treatment-induced antibodies may complicate administration to the contralateral eye or subsequent redosing [29, 30]. Immune responses against the bacterially derived Cas component or newly expressed protein could represent additional concerns, particularly when expression is sustained.

A second challenge is that AAV vectors may drive prolonged expression of the ABE and sgRNA in post-mitotic retinal neurons. Permanent genomic correction does not require persistent base editor activity, and prolonged exposure could increase the cumulative risk of guide-dependent off-target editing, bystander editing within the target window, or guide-independent DNA or RNA deamination. Genome-wide analyses have shown that base editors possess off-target profiles distinct from those of conventional CRISPR-Cas9 systems and therefore require editor-specific assessment [31]. Earlier generations of ABE were also associated with extensive guide-independent RNA editing, although newer variants, including ABE9, have substantially reduced such activity [32]. Nevertheless, low-frequency events may become relevant under sustained *in vivo* expression, particularly in long-lived retinal neurons.

Although the present study specifically targeted the p.Q670X mutation, nonsense mutations account for a substantial fraction of pathogenic *WFS1* variants. The rapidly expanding repertoire of base editors and PAM-flexible Cas proteins may therefore broaden the applicability of mutation-specific correction strategies to additional WFS1 alleles. However, each variant will require individualized optimization and validation with respect to editing efficiency, bystander editing, and safety.

Translational development should therefore prioritize rigorous assessment of on-target correction, bystander editing, predicted and unbiased genome-wide off-target sites, transcriptome-wide RNA editing, vector biodistribution, and long-term retinal inflammation. Strategies that limit editor exposure, including self-inactivating constructs, regulated expression constructs, mRNA or ribonucleoprotein delivery, and engineered virus-like particles, may reduce the risks associated with persistent AAV-mediated expression. Transient delivery is particularly attractive because the desired DNA correction is permanent even after the editor has been cleared.

Together, our findings identify retinal dysfunction as an early and therapeutically tractable consequence of WFS1 deficiency and demonstrate that mutation-specific adenine base editing can modify disease progression *in vivo*. While improvements in delivery efficiency, cellular coverage, and long-term safety evaluation remain necessary, these results provide a foundation for the development of precision genome-editing therapies for Wolfram syndrome and related inherited optic neuropathies.

## Author contributions

SB designed and performed experiments, analyzed data, coordinated the study and contributed to the writing of the manuscript. MAGDRH, MB, FAN, TVB, ADV, IK, LC designed and performed experiments, and analyzed data. MC, CV, LM designed the experiments, analyzed data, coordinated the study and edited the manuscript. LDG designed the experiments, analyzed data, coordinated the study and contributed to the manuscript. All authors read and approved the final manuscript.

## Data availability

All datasets are available from the corresponding author on reasonable request.

## Declarations

### Ethical approval

All animal experiments were performed according to the European directive 2010/63/EU and approved by the KU Leuven institutional ethics committee for animal research (project no. Bio-P118/2023)

## Acknowledgements

We thank the teams of Fumihiko Urano (Washington University School of Medicine) and Samagya Banskota (Boston University College of Engineering) for fruitful scientific discussions, Evelien Herinckx for animal care, Mariana Esteve-Igoillo (Université Libre de Bruxelles) for assistance with the intraperitoneal glucose tolerance tests, and Rudi D’Hooge (KU Leuven) for assistance with the behavioural experiments. We are grateful to the Wolfram syndrome community — patients, their families, and the patient organisations that support this work — for their continued engagement and encouragement.

