## Supplemental figures for "In vivo base editing rescues visual function in a Wolfram syndrome mouse model"

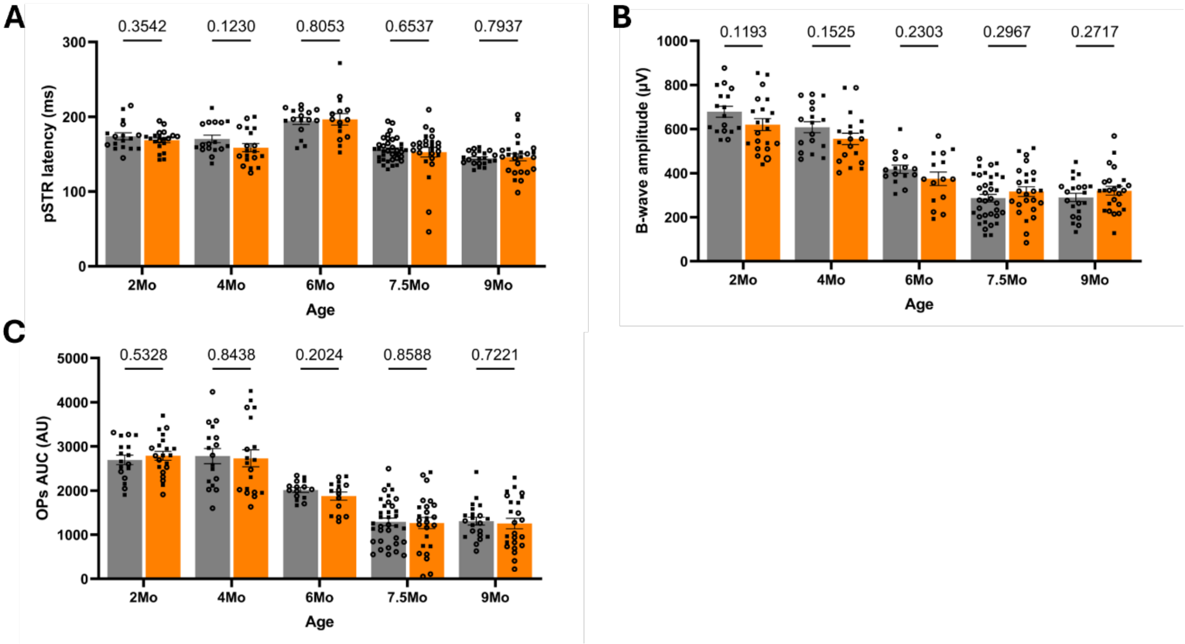


**Supplementary Figure S1. pSTR latency, b-wave amplitude, and oscillatory potentials are preserved in homozygous *Wfs1* p.Q670X mice. (A)** Positive scotopic threshold response (pSTR) latency in female (round) and male (square) wild-type and homozygous *Wfs1* p.Q670X mice at 2, 4, 6, 7.5, and 9 months of age. No significant genotype differences were detected at any age. **(B)** ERG b-wave amplitude across the same age range. B-wave amplitudes did not differ significantly between genotypes. **(C)** Area under the curve of the oscillatory potentials (OPs AUC). No significant genotype differences were observed at any age. Grey denotes wild-type mice and orange denotes homozygous *Wfs1* p.Q670X mice. Data are shown as individual animals with mean ± SEM. Exact *P* values are indicated above the corresponding comparisons.

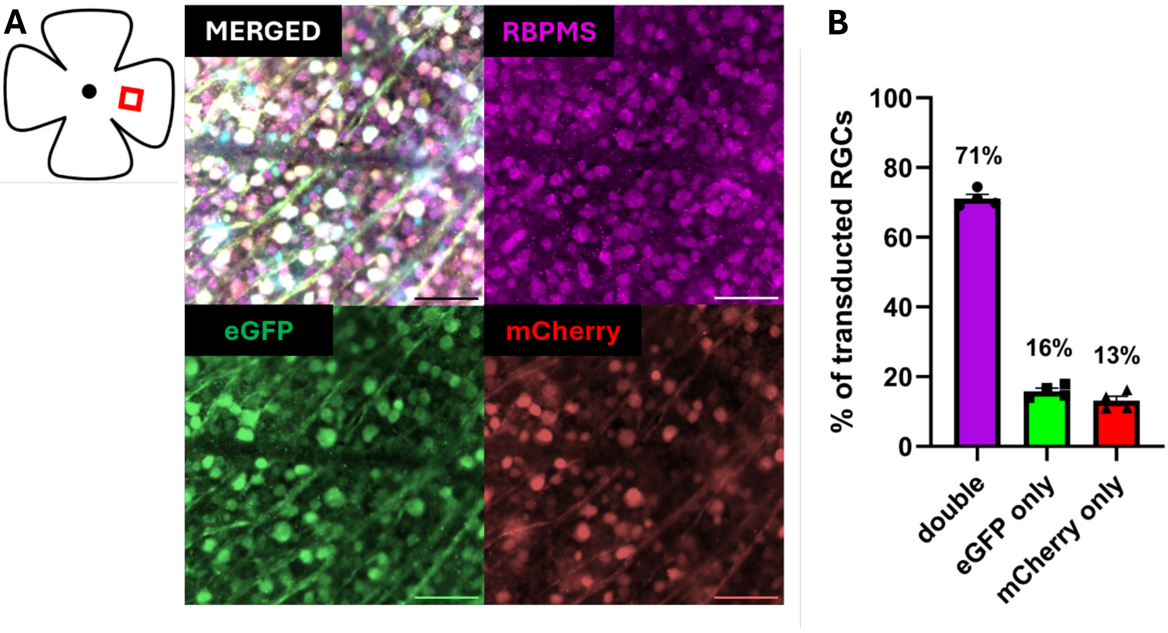


**Supplementary Figure S2. Dual AAV2.2 delivery enables efficient co-transduction of retinal ganglion cells in vivo. (A)** Representative retinal flat-mount images following co-injection of AAV2.2-hSyn1-eGFP and AAV2.2-hSyn1-mCherry. Retinal ganglion cells were identified by RBPMS immunolabeling. Merged images show cells expressing both reporters, while the individual channels display RBPMS, eGFP, and mCherry. Scale bars = 100 μm. **(B)** Quantification of reporter expression among transduced RGCs. Approximately 71% of RGCs were co-transduced by both vectors, whereas 16% expressed eGFP only and 13% expressed mCherry only. Data are presented as individual retinas with mean ± SEM.
